# New genomic insights into the emerging yeast pathogen *Diutina rugosa*: phylogenomics and antifungal resistance determinants

**DOI:** 10.64898/2026.12.14.773789

**Authors:** Frédéric Bigey, Anita Boisrame, Marc Wessner, Corinne Cruaud, Jean-Marc Aury, Cécile Neuveglise

**Affiliations:** SPO, Univ Montpellier, INRAE, Institut Agro, Montpellier, France; AgroParisTech, Université Paris-Saclay, Palaiseau, France; Génomique Métabolique, Genoscope, Institut François Jacob, CEA, CNRS, Univ Evry, Université Paris-Saclay, Evry, France; Genoscope, Institut François Jacob, CEA, Univ Evry, Université Paris-Saclay, Evry, France

**Keywords:** emerging yeast pathogen, chromosome-level assembly, phylogenomics, mating-type locus, virulence gene amplification, GPI-anchored proteins, antifungal resistance

## Abstract

Among non-albicans yeast species of medical relevance, *Diutina rugosa* and *Diutina catenulata* are recognized as emerging human pathogens within the genus *Diutina*. *D. rugosa* is the most studied, responsible for fungemia outbreaks in hospital settings. Here, we present a chromosome-level genome assembly of the type strain CBS 613^T^ with thoroughly curated annotation, providing an updated reference resource. A phylogenomic analysis confirms the monophyly of the *Diutina* genus within the *Debaryomycetaceae*. The mating-type locus is incomplete and variable across all *Diutina* species, suggesting impaired sexuality. The transposable element repertoire of *D. rugosa* consists only of retrotransposons. Among the 332 predicted secreted proteins, 83 (25%) carry a GPI anchor, 19 of which (23%) have a documented role in adhesion and virulence in *Candida albicans*. A comparative survey of antifungal resistance and virulence genes reveals copy-number amplification of multidrug efflux transporters and iron acquisition genes in *D. rugosa*.

## Introduction

*Diutina rugosa* (formerly *Candida rugosa*) forms, together with closely related species (*D. mesorugosa*, *D. neorugosa*, *D. pararugosa*, *D. pseudorugosa*), a complex of yeast species reported as emerging causative agents of human infections [1, 2, 3, 4, 5, 6]. A taxonomic revision based on multilocus sequence analysis demonstrated that this group is not closely related to *Candida* type species (*Candida albicans*) and differs from the closely related *Candida glaebosa* complex recently reclassified in the genus *Suzukiozyma* [7], supporting the recognition of *Diutina* as a separate genus in the Debaryomycetaceae family [8]. The genus now comprises ten species [9].

Historically, *D. rugosa* has been widely exploited for lipase production, either as free enzymes or lipases immobilized on biopolymer-based nanomaterial. *D. rugosa* lipases are highly versatile enzymes used in various industries, including the pharmaceutical, food, detergent and cosmetic industries. Their applications include fatty acid production, lipid and ester synthesis, and the kinetic resolution of racemic mixtures [10, 11, 12].

Although the natural habitat of *D. rugosa* remains largely unknown, clinical and environmental studies have revealed that it is a medically relevant opportunist with a more broader ecological distribution than previously appreciated [13]. Initially considered a pathogen of veterinary relevance, it is now recognized as an emerging agent of human infections around the world, particularly in Latin America and Asia [14, 15, 16]. During the ARTEMIS DISK Antifungal Surveillance Program (1997–2007), it ranked eleventh among *Candida* species isolated from clinical samples, with a progressive decrease in susceptibility to azole antifungal agents during that period [15, 17]. Additional studies investigated the susceptibility profile of *Diutina rugosa* strains to various antifungal agents. Although there was significant variability between strains, they generally exhibited good sensitivity to micafungin, flucytosine, voriconazole, ketoconazole, and anidulafungin [18], but displayed high fluconazole and echinocandin MIC values [19].

Antifungal resistance and virulence in pathogenic yeasts rely on well-characterized sets of genes [20]. In *C. albicans*, resistance to azoles and echinocandins is typically associated with mutations or upregulation of the drug targets *ERG11* [21, 22, 23, 24, 25], and *GSC1* /*FSK1* [26], and with increased copy number of genes encoding efflux pumps (*CDR1*, *MDR1*) and their regulators (*TAC1*, *MRR1*) [21]. Virulence depends on cell wall GPI-anchored proteins that mediate adhesion and immune evasion, such as the Agglutinin-Like Sequence (ALS) family and Hyr1 [27, 28, 29]. It also relies on the secretion of hydrolytic enzymes, which play a central role in pathogenicity; the three most important extracellular hydrolases of *C. albicans* are secreted aspartyl proteases (SAPs), phospholipase B, and lipases [30, 31]. Competition for essential metals shapes host–fungus interactions: pathogens must scavenge iron, zinc, copper, or manganese from host tissues while resisting metal-based host defenses, which relies on specialized transporters and regulatory pathways [32]. While these determinants of antifungal resistance and virulence have been extensively characterized in *C. albicans* and other major pathogenic yeasts, their presence, copy number, and conservation across the *Diutina* genus remain largely unexplored. This knowledge gap largely reflects the limited availability of genomic resources for this genus.

Genome resources are essential to support taxonomic resolution, antifungal resistance studies, and genomic analysis of virulence of the *Diutina* complex. Although assemblies for eight *Diutina* species are now available [33, 34], only two genomes have been annotated to date. The genome of *D. catenulata* CBS 565^T^ was assembled at the chromosome level [35], while the sole annotated assembly of *D. rugosa* CBS 613^T^ remains highly fragmented (169 scaffolds, acc. number GCF_008704595.1, [33]).

Here, we present a chromosome-level assembly of the *D. rugosa* CBS 613^T^ genome with thoroughly curated annotation, providing an improved reference resource. In addition, we report a phylogenomic analysis of the *Diutina* genus, a comparative analysis of the mating-type locus (MTL), and a survey of transposable elements. We also investigated the pathogenic potential of *D. rugosa* through genome-wide analyses of GPI-anchored proteins and copy-number variation in genes associated with antifungal resistance and virulence in pathogenic yeasts.

Here, we present a chromosome-level assembly of the *D. rugosa* CBS 613^T^ genome with thoroughly curated annotation, providing an updated reference resource. In addition, we report a phylogenomic analysis of the *Diutina* genus, a comparative analysis of the mating-type locus (MTL), and a survey of transposable elements. We also investigated the pathogenic potential of *D. rugosa* through an analysis of its GPI-anchored proteins and a comparative survey of copy-number variation in genes associated with antifungal resistance and virulence in pathogenic yeasts.

## Materials and methods

Microbiological techniques, sequencing protocols, and genome assembly and annotation procedures used in this study are described in detail elsewhere [35], and a shortened version is provided in the accompanying Supplementary Information document. The methods specific to the genomic analyses presented here are described below.

### Phylogenomics tree inference

Genomes from 39 yeast species were downloaded from the NCBI genome page (Supplementary Table 1). Single-copy proteins were detected using BUSCO v6.0.0 [36] with the parameters --mode genome --metaeuk --lineage_dataset saccharomycetes_odb12. A custom python script was used to parallelize the generation of multiple protein alignments from proteins detected by BUSCO in genome assemblies (https://github.com/bigey/BUSCO-phylogenetics-pipeline). A total of 1171 proteins were used for tree inference. Each protein family was aligned using MAFFT v7.526 [37] with default parameters and alignments were trimmed using ClipKIT v2.14.0 [38] in smart-gap mode (--mode smart-gap). The resulting alignments were concatenated in a supermatrix containing 892,904 amino-acids. A maximum-likelihood (ML) tree was inferred using IQ-TREE v3.1.4 [39] and the LG+F+R4 protein substitution model (-m LG+R4+F). Branch support were assessed using an ultra-rapid bootstrap approximation (--ufboot 1000). Additionally, for each individual protein family (*n* = 1171), an ML tree was inferred with IQ-TREE using the same parameters as above. Individual tree files (newick format) were concatenated (one tree per line, concat.tree.file.nwk), and concordance factors (gCF and sCF) were computed using IQ-TREE with the parameters --gcf concat.tree.file.nwk --scf 1000. The tree was drawn using ggtree, ggtreeExtra, and ggnewscale R packages [40, 41, 42].

### Genome relatedness index

Calculation of the average nucleotide identity (ANI) between *Diutina* species was performed using PyOrthoANI v0.7.0 [43]. The pairwise distances between genomes (*K_r_*), based on an alignment-free method, were calculated using the genomediff command from GenomeTools v1.6.6 [44].

### GPI anchor prediction

Secretory proteins in *D. rugosa* were selected based on the simultaneous prediction of a signal peptide by both SignalP v6.0 [45] and TargetP v2.0 [46]. For these proteins, the presence of a glycosylphosphatidylinositol (GPI) anchor was predicted using the NetGPI v1.1 web service (https://services.healthtech.dtu.dk/services/NetGPI-1.1; [47]).

### Search for antifungal resistance and virulence gene orthologs

A list of *C. albicans* genes involved in antifungal resistance and virulence was compiled from the literature. Annotated genome sequences of six medically relevant yeast species [48] were downloaded from EBI/NCBI (Supplementary Table 1). Protein sequences were obtained by translation of CDS features. Genome-wide orthologs were identified using Proteinortho v6.3.6 with the following command: proteinortho6.pl -singles -keep -p=diamond -identity=40 -e=1e-10 -cov=50. The selected *C. albicans* genes involved in resistance and virulence were then searched for their corresponding orthologs or paralogs in the other proteomes.

## Results

### Updated genomic resources for *D. rugosa*

The type strain of *D. rugosa* (CBS 613^T^), selected for this study, is diploid as estimated by flow cytometry (Supplementary Information Methods). The genome was sequenced and assembled using a hybrid strategy and the assembly quality was assessed using multiple approaches (Supplementary Information). The k-mer distribution analysis of the sequencing reads and assembly was performed to estimate assembly completeness (Supplementary Figure 1). A single k-mer frequency peak indicated that the genome is highly homozygous and that all k-mers in the reads were recovered in assembly, with the exception of those attributable to sequencing errors. Sequencing reads were mapped onto the genome assembly and their coverage did not show notable variation along the chromosomes, suggesting the absence of assembly errors or segmental duplications (Supplementary Figure 2).

The nuclear genome is 13.8 Mb in size, with a GC content of 49.8%, and comprises six near-complete chromosomes ranging from 0.7 to 5.1 Mb (Figure 1; GCA_965362145.2). This assembly is larger and more contiguous than the previously reported assembly of the same strain (13.4 Mb, 49.6% GC, 169 nuclear scaffolds; GCF_008704595.1; [33]). Key genome characteristics are presented in Table 1 and Supplementary Table 1.

**Figure 1:**
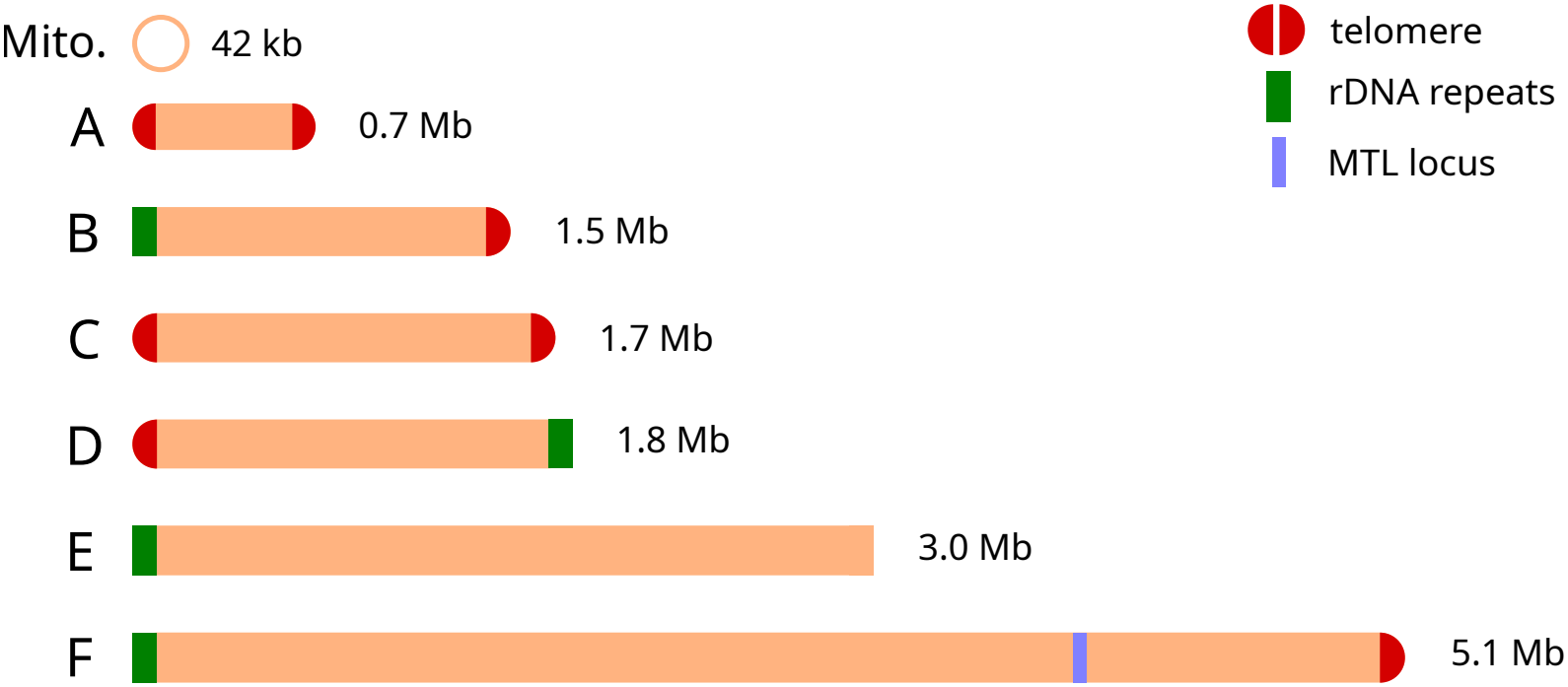
Schematic representation of the chromosomes. Chromosome sizes are given on the right. Telomeres are shown as red half-circles, and chromosome ends terminating in rDNA repeat units are shown in green. The mating-type locus (MTL) on chromosome F is shown in pale blue.

**Table 1:**
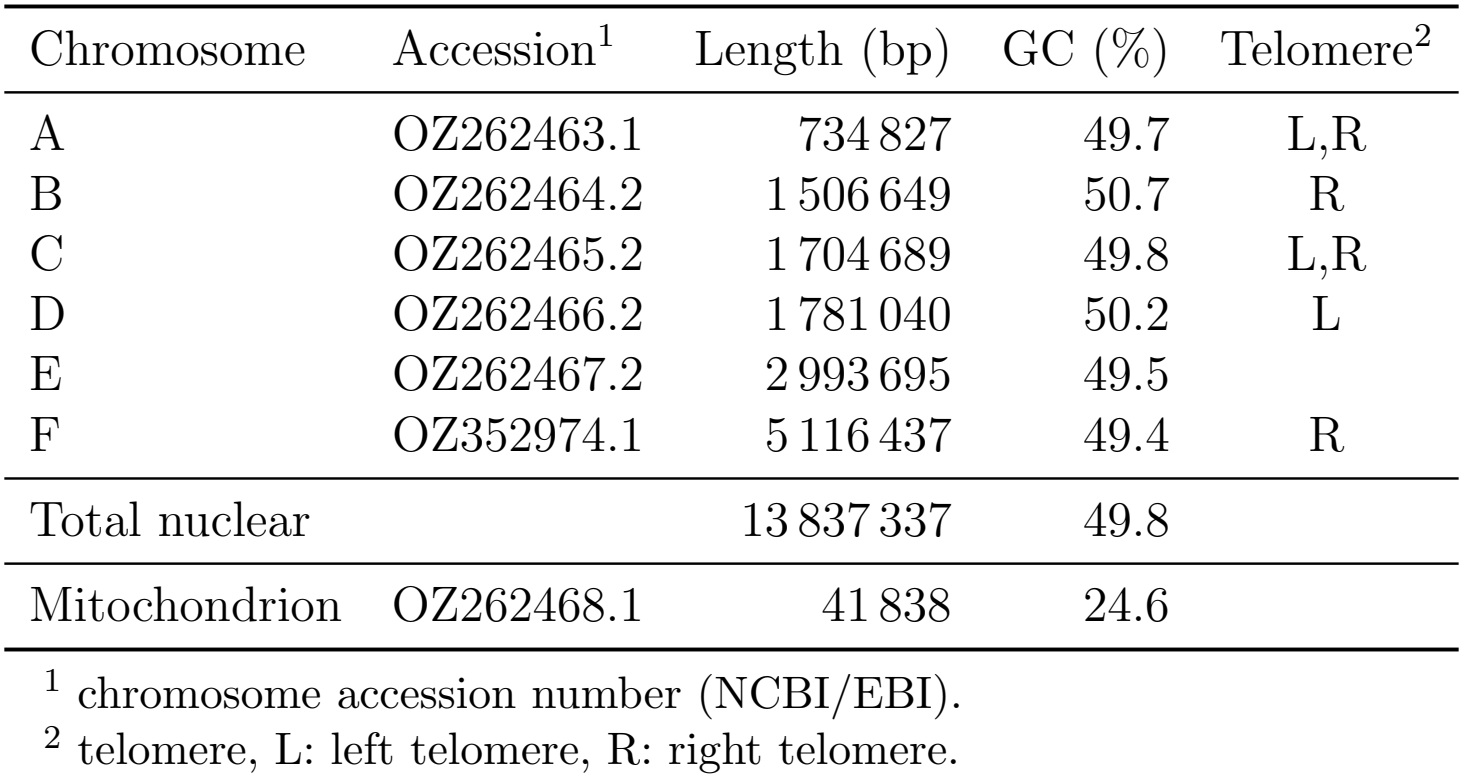
Characteristic of the genome assembly of *D. rugosa* CBS 613^T^ (assembly accession: GCA_965362145.2).

Telomeric repeats of 31 bp were identified at the sequence extremities, confirming that at least two telomere-to-telomere chromosomes were obtained (chromosomes A and C). This long repeat (5*^′^*-GATGTTAGAACCAAACACTCGCTTGGGCGTT-3*^′^*) is unrelated to the canonical 5*^′^*-TTAGGG-3*^′^* motif, a finding consistent with observations in yeasts of the subphylum Saccharomycotina, which show the most variable telomeric repeats among all yeasts, both in sequence and length [49].

A thorough manual curation of the structural annotation was performed using RNA-seq data to refine the start codons and intron boundaries (Supplementary Information Methods). The resulting annotation indicates that the nuclear genome of *D. rugosa* CBS 613^T^ encodes 6069 CDSs, considerably greater than the 5819 CDSs reported in the previous assembly (GCF_008704595.1). The proportion of intron-containing genes is low (*n* = 257, 4.2%), with introns rarely observed in the 5’-untranslated regions (5*^′^*-UTR, *n* = 19) and absent from the 3*^′^*-UTR. Only 178 intron-containing genes were previously reported by [33]. After curation, the proportion of complete single-copy BUSCO genes increased to 98.9% (protein mode), which is a significant improvement over the previous assembly (97.1%, recomputed using the same version of the BUSCO database).

In addition to protein-coding genes, 396 nuclear tRNA genes were predicted. Four rDNA loci were located at the extremities of chromosomes where telomere repeats are lacking (chromosomes B, D, E, and F). A complete summary of genomic features is provided in the Supplementary Table 1.

The assembled mitochondrial genome was circular, 41,838 bp in length, with a GC content of 24.6%. Mixão et al. [33] reported an identical size and a high proportion (34.5%) of reads that corresponded to the mitochondrial genome. In our assembly, this proportion was 25% (Supplementary Table 1), consistent with a high number of mitochondrial copies per cell on average. As no mitochondrial sequence could be retrieved from the RefSeq assembly (GCF_008704595.1), nor from the core nucleotide BLAST database (accessed June 2026), comparisons were therefore made with the data reported from the article of Mixão et al. [33]. We identified 22 CDSs and 25 tRNA genes, all oriented in the same direction. Of the 22 CDSs, 13 had previously been annotated. Additionally, we identified 8 putative intron-encoded homing endonucleases containing either a LAGLIDADG or a GIY-YIG domain: two encoded within *cob* (apocytochrome b) and 6 within *cox1* (cytochrome c oxidase subunit 1). Regarding discrepancies, *nad5* (NADH dehydrogenase subunit 5) was absent from their figure and *nad4L* (NADH dehydrogenase subunit 4L) was reported as missing from their annotation.

During genome annotation, numerous transposable elements were detected (Supplementary Table 1). All belong to Class I transposons (retrotransposons), with three superfamilies represented: 7 elements belong to the *Ty1* /*copia* (*Pseudoviridae*) superfamily (two variants: *copia1* and *copia2*), and 12 to the *Ty3* /*gypsy* (*Metaviridae*) superfamily (two variants: *gypsy1* and *gypsy2*). Additionally, 13 LINE retrotransposons belonging to the *L1* superfamily were detected, though mostly as truncated or degenerate copies. The recently described (Class II) DNA transposon *Dici* characterized in several strains of *D. catenulata* [35] was not detected in *D. rugosa* CBS 613^T^.

Our chromosome-level assembly GCA_965362145.2 provides a complete genomic framework for investigating biologically relevant features of this species.

### Phylogenomic relationships of *Diutina* species and related taxa

Using SSU and LSU rRNA gene phylogeny, Khunnamwong et al. [8] proposed the new genus *Diutina* to accommodate eight *Candida* species: *C. rugosa*, *C. catenulata*, *C. mesorugosa*, *C. neorugosa*, *C. pseudorugosa*, *C. ranongensis*, *C. scorzettiae*, and *C. siamensis*. A phylogenomic tree inferred from currently available genome resources [34] confirms that *Diutina* genus forms a monophyletic clade clearly separated from other representatives of the *Debaryomycetaceae* family (Figure 2).

**Figure 2:**
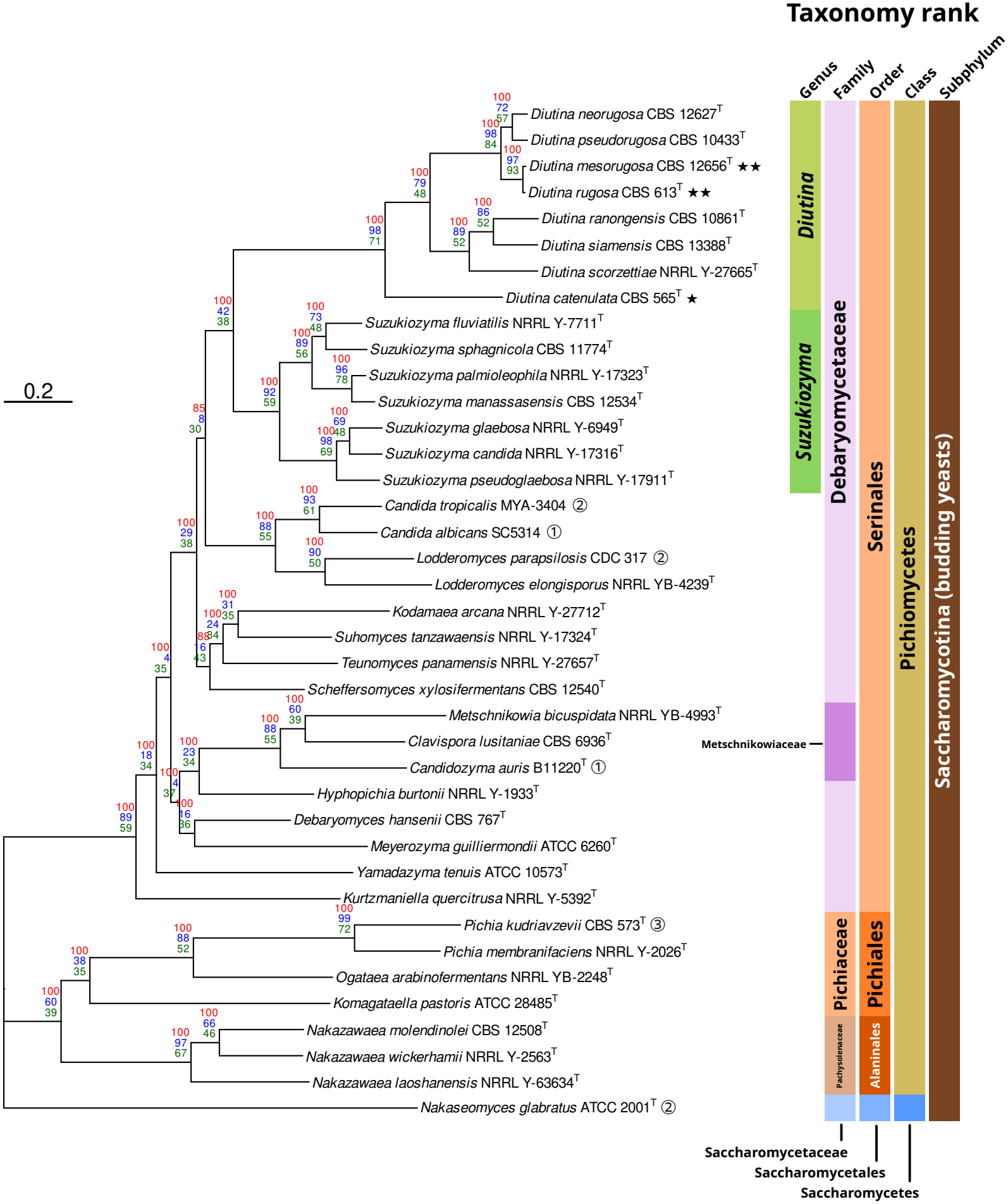
Phylogenomic relationships of *Diutina* species and related taxa. The maximum-likelihood tree was inferred with IQ-TREE from a supermatrix of 1171 single-copy BUSCO genes (892,904 amino-acid sites) across 39 genomes (see Methods and Supplementary Table 1), using *Nakaseomyces glabratus* as outgroup. The LG+F+R4 substitution model was applied for tree optimization. Bootstrap support values (1000 replicates) are shown in red, gene concordance factors (gCF) in blue, and sequence concordance factors (sCF) in green. Species of medical concern are labeled according to WHO fungal priority pathogen groups [48]: 1, critical; 2, high; 3, medium. *Diutina* species considered as emerging opportunists are labeled: ⋆, uncommon; ⋆⋆, prominent.

Based on a five-gene multilocus phylogeny, Ming et al. [2] showed that *D. mesorugosa* strains shared at least 98.4% sequence similarity with *D. rugosa*, a value close to the species boundary and insufficient to serve as the sole criterion for species delimitation. Our phylogenomic tree, based on 1171 protein sequences from type strain genomes, supports the separation of the two species (bootstrap 100%). To further assess their boundaries, we computed two genome relatedness metrics commonly used for species delineation (Supplementary Table 1). Conspecificity is often indicated by ANI values above 95 ± 0.5% and *K_r_* values below 0.05 [50]. Between these two species, the observed values of ANI (95.0%) and *K_r_* (0.05) lie at the edge of these thresholds, showing that conspecificity cannot be ruled out. Sequencing additional strains from both species will be necessary to evaluate their intra- and inter-species divergence.

### Mating-type locus organization across *Diutina* species

The sexual status of *Diutina* yeasts is unclear. Analysis of synteny surrounding the mating-type locus (MTL) revealed a conserved genomic architecture within the genus (Figure 3), similar to that observed in *Dujonia railenensis* (formerly *Candida railenensis*) and *Candida anglica* [51], with mating pathway genes located between *RCY1* and *PIK1*. In both parasexual and fully sexual species, two alleles at the MTL locus, also called idiomorphs, control cell identity: transcriptional regulators *α*1 and *α*2 (at the MTL*α* locus in *α* cells) and *a*1 and *a*2 (at the MTL*a* locus in *a* cells). All *Diutina* species exhibit an incomplete MTL locus: six of the eight species carry only a single MTL*α*1 gene, while only MTL*a2* was detected in *D. rugosa* and *D. scorzettiae*. The high sequence divergence of the *α*1 and *a2* proteins relative to their counterparts in other species raises the possibility that these represent pseudogenized relics of an ancestral mating-type locus. Two additional CDSs of unknown function were detected between *RCY1* and *PIK1* in *D. rugosa*. The MTL loci of *D. ranongensis*, *D. siamensis*, and *D. scorzettiae* exhibit further rearrangements. Specifically, the genomic region containing the *RCY1, MRPL36*, and *CCT7* genes is inverted, and the mating-type genes are flanked by a large CDS encoding a hypothetical protein of over 1000 aa (referred to as protein C) and *PIK1*. The most extreme case is observed in *D. scorzettiae*, where *RCY1* is located 30 kb upstream of *PIK1*.

**Figure 3:**
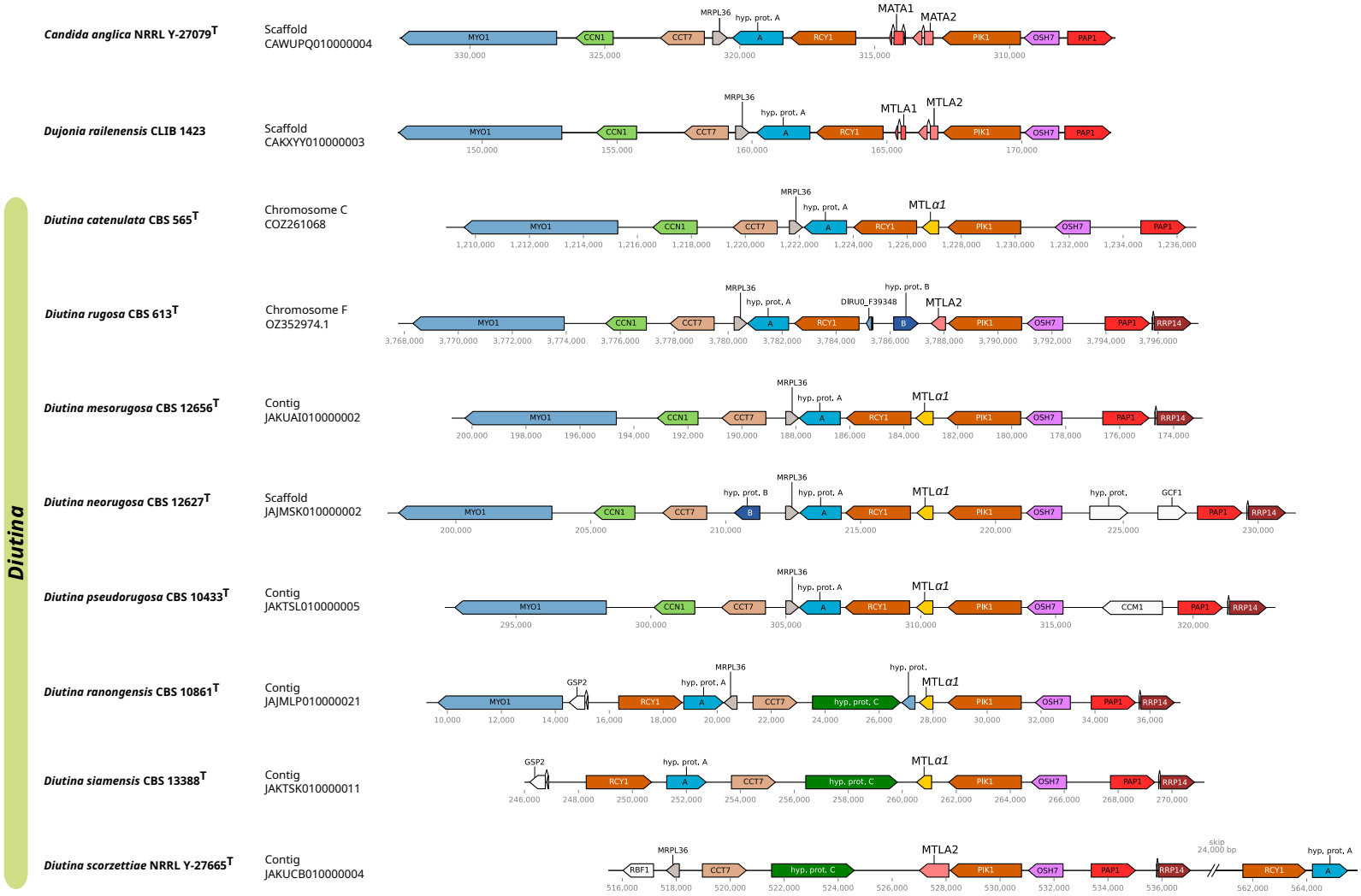
Mating-type locus organization across *Diutina* species. A conserved genomic organization is observed within the genus, similar to that described in *Candida anglica* and *Dujonia railenensis*, with mating pathway genes located between *RCY1* and *PIK1*. Species, strain names, and sequence accession numbers are indicated on the left. Genes conserved in synteny across species are shown in the same color and labeled with their corresponding gene names. Genes not conserved in synteny are shown in white.

Altogether, this incomplete configuration of the MTL locus suggests that the mating pathway may be impaired across the *Diutina* genus. In *D. rugosa*, the absence of sexuality is further supported by multilocus phylogenetic analyzes showing that strains are separated into two distinct clades with pronounced clonality [2, 1].

### *D. rugosa* harbors a large repertoire of GPI-anchored proteins

In pathogenic fungi, the cell wall and its associated proteins play a key role in host tissue adhesion and modulation of the immune response [27]. The major class of cell wall proteins in *C. albicans* comprises glycosylphosphatidylinositol (GPI)-anchored proteins [52]. Among the 332 secreted proteins identified in *D. rugosa*, 83 (25%) were predicted as putative GPI-anchored proteins (Supplementary Table 1), of which 50 (60%) have no known function and are annotated as hypothetical proteins.

At least twelve are involved in cell wall biogenesis and contribute to the establishment and maintenance of its structural architecture: three 1,3-*β* glucanases (two Toh1 and Pga52), three mannan endo-1,6-*α*-mannosidases (two Dfg5 and Dcw1), two extracellular glycosidases (Crh11 and Utr2), two members of the Ecm33 family (surface proteins required for cell wall integrity), a 1,3-*β*-glucanosyltransferase (Pga4), and a glucan 1,3-*β* glucosidase (Exg1). These proteins are widely conserved among fungi and are present in the genomes of all surveyed yeasts.

Given that *D. rugosa* is an emerging pathogen [15], GPI-anchored proteins involved in cell adhesion are of particular interest, as they may contribute to host tissue adhesion and fungal pathogenicity. Four GPI-anchored proteins contain a domain corresponding to the N-terminal domain of Agglutinin-Like proteins (Pfam domain PF11766): Als5 and three hypothetical proteins. In *C. albicans*, ALS proteins are adhesins mainly involved in host–pathogen interactions [28]. Similarly, three proteins (Hyr3 and two hypothetical proteins) carry a conserved domain corresponding to the HYphally Regulated protein family (Pfam domain PF11765). In *C. albicans*, Hyr1 is an important virulence factor that confers resistance to phagocyte-mediated killing [29]. Four Pga1/Kre1 homologs (Pfam domain PF17056), required for proper adhesion of *C. albicans* to human epithelial cells and biofilm formation [53] were also predicted to carry GPI anchors.

Three additional categories of GPI-anchored proteins are associated with virulence in fungal pathogens. The first includes proteins involved in the utilization of heme, a major source of iron in the human host. An eight-cysteine-containing domain (SMART domain smart00747), characteristic of hemophore proteins [54] was identified in three proteins: Rbt5, Pga7, and a hypothetical protein. The second group comprises proteins with protease activity, including secreted aspartyl proteases (SAP family; [30]) and yapsines. Yapsines have been shown to suppress the host innate immune response in *N. glabratus* [55]. In *D. rugosa*, three proteins contain a conserved domain characteristic of the SAP family (CDD domain cd05474), while three others are homologous to Yps1 and Yps3. The third category includes two lysophospholipases, Plb1 and Plb3, involved in host cell lysis [31].

Altogether, 19 of the 83 GPI-anchored proteins (23%) have a documented role in adhesion and virulence in *C. albicans*, suggesting that *D. rugosa* has the molecular tools to adhere to and invade host tissues. This prompted us to examine other determinants of antifungal resistance and virulence across major pathogenic yeast species.

### *D. rugosa* shares antifungal resistance and virulence determinants with other pathogenic yeasts

We surveyed genes associated with antifungal resistance and virulence in eight pathogenic yeasts (Table 2; Supplementary Table 1). The core drug targets, including *ERG11* (encoding lanosterol 14-*α*-demethylase, the target of azoles) and *GSC1* (also named *FKS1*, encoding *β*-1,3-glucan synthase, the target of echinocandins), are present as single-copy genes in all species. Their presence alone does not confer resistance: specific mutations altering drug binding, or upregulation leading to increased intracellular target abundance, are required. For example, point mutations in specific regions of *ERG11* decrease drug inhibition in *C. albicans* [23, 22, 25]. Specific mutations in *ERG11* and *FKS1* have also been reported as the primary drivers of antifungal resistance in *D. catenulata* [56, 24]. Comparison of the *D. rugosa* Erg11 and Fks1 sequences with those of *C. albicans* and *D. catenulata* did not reveal any of the substitutions reported in resistant isolates, although the susceptibility profile of *D. rugosa* CBS 613^T^ remains to be determined.

**Table 2:** Conservation of antifungal resistance and virulence genes detected in *D. rugosa* or *D. catenulata* across medically relevant yeast species. A complete list is provided in Supplementary Table 1.

|  |  |  | **Yeast pathogen**<sup>2</sup> |  |  |  |  |  |  |  |
| **Gene** | **Role in pathogenicity** | **Biological function**<sup>1</sup> | *Candida albicans* | *Candidozyma auris* | *Candida tropicalis* | *Lodderomyces parapsilosis* | *Nakaseomyces glabratus* | *Pichia kudriavzevii* | *Diutina catenulata* | ***Diutina rugosa*** |
|---|---|---|---|---|---|---|---|---|---|---|
| **ERG11** | drug target | lanosterol 14-α-demethylase, target of azole drugs | 1 | 1 | 1 | 1 | 1 | 1 | 1 | 1 |
| **GSC1** | drug target | β-1,3-glucan synthase subunit, target of echinocandin drugs | 1 | 1 | 1 | 1 | 1 | 1 | 1 | 1 |
| **CDR1/2** | drug resitance | multidrug efflux transporter | 4 | 3 | 4 | 5 | 2 | 3 | 2 | 2 |
| **MDR1** | drug resitance | multidrug efflux transporter | 1 | 1 | 2 | 3 | 2 | 0 | 2 | 4 |
| **TUP1** | virulence factor | master transcriptional corepressor of filamentous growth | 1 | 1 | 0 | 1 | 2 | 1 | 1 | 1 |
| **CPH1** | virulence factor | transcription factor, regulates morphogenesis, mating, and biofilm for-mation | 1 | 1 | 1 | 1 | 0 | 0 | 1 | 1 |
| **PLB3** | virulence factor | phospholipase B, hydrolyzes phospholipids in host cell membranes | 1 | 1 | 1 | 2 | 1 | 1 | 0 | 1 |
| **PLB5** | virulence factor | phospholipase B, hydrolyzes phospholipids in host cell membranes | 1 | 1 | 1 | 1 | 0 | 0 | 1 | 1 |
| **PLC1** | virulence factor | phospholipase C, phosphoinositide-specific, roles in stress resistance | 1 | 1 | 1 | 1 | 0 | 0 | 1 | 1 |
| **SAP9** | virulence factor | secreted aspartyl protease | 1 | 1 | 1 | 2 | 0 | 0 | 1 | 1 |
| **SIT1** | virulence factor | siderophore-iron chelates transporter | 1 | 2 | 2 | 3 | 1 | 0 | 2 | 1 |
| **FRE10** | virulence factor | major cell-surface ferric-chelate reductase | 1 | 1 | 1 | 1 | 0 | 0 | 6 | 2 |
| **PGA1** | virulence factor | GPI-anchored protein, required for normal adhesion to host cells | 1 | 1 | 1 | 1 | 0 | 0 | 0 | 1 |
| **PGA26** | virulence factor | GPI-anchored adhesin-like protein, required for normal virulence | 1 | 1 | 1 | 0 | 0 | 0 | 1 | 1 |

<sup>1</sup> A detailed description of its biological function is available in Supplementary Table 1.
<sup>2</sup> Strain used: *Candida albicans* SC5314, *Candidozyma auris* B8441, *Candida tropicalis* MYA-3404, *Lodderomyces parapsilosis* CDC 317, *Nakaseomyces glabratus* CBS 138<sup>T</sup>, *Pichia kudriavzevii* CBS 573<sup>T</sup>, *Diutina catenulata* CBS 565<sup>T</sup>, and *Diutina rugosa* CBS 613<sup>T</sup>; references of the genome sequences used are provided in Supplementary Table 1.

Azole resistance can also arise from copy-number variation (CNV), and increased gene dosage of efflux pumps and their regulators is frequently associated with enhanced drug tolerance [21]. All species harbor 2–5 copies of the multidrug efflux transporters *CDR1* /*CDR2*, although Proteinortho did not clearly distinguish between the two paralogs. Between none and four copies of the multidrug efflux pump *MDR1* were detected across species, with *D. catenulata* and *D. rugosa* harboring 2 and 4 copies, respectively.

Conservation was less consistent among genes regulating the expression of drug efflux transporters. The *C. albicans* transcription factor *TAC1*, which controls *CDR1* /*CDR2* and *ERG11* expression, was detected in only four species, and *MRR1*, which regulates *CDR1* /*CDR2* and *MDR1*, in only three (Supplementary Table 1). Transcription regulators involved in filamentous growth, morphogenesis, and virulence showed variable conservation. *TUP1* was present as a single copy in most species, with the exception of *N. glabratus* (2 copies) and *Candida tropicalis* (absent), while *CPH1* was detected in only six species including *D. rugosa* and *D. catenulata*.

The transcription factors *RBF1* and *EFG1* were the least conserved, detected in only four and three species, respectively (Supplementary Table 1). Genes associated with host-pathogen interactions also show frequent CNVs. *PLB1*, encoding phospholipase B, which contributes to fungal pathogenicity by hydrolyzing phospholipids in host cell membranes, is present in two copies in *C. albicans* and *C. tropicalis*, and three copies in *Lodderomyces parapsilosis* but was not detected in *D. rugosa* or *D. catenulata*. However, *PLB3*, *PLB5*, and *PLC1*, three GPI-anchored phospholipases, are present in almost all species.

Considerable amplification was observed in the secreted aspartyl protease (SAP) family, a group of key virulence factors in *C. albicans*. These acidic hydrolases degrade host proteins including components of the immune system and extracellular matrix, thereby facilitating tissue invasion, immune evasion, and nutrient acquisition [30]. SAP family expansion was most pronounced in *C. albicans* (10 copies), *L. parapsilosis* (7 copies), and *C. tropicalis* (5 copies), whereas orthologs were absent from *N. glabratus* and *Pichia kudriavzevii*. Only a single ortholog (*SAP9*) was detected in *D. catenulata* and *D. rugosa*. However, three additional putative GPI-anchored proteins carrying a pepsin-like protease domain (CDD:cd05474) were identified in *D. rugosa* during the GPI-anchored protein survey described above, suggesting a broader repertoire of aspartyl proteases in this species than orthology alone would indicate.

Iron acquisition is recognized as a virulence-associated trait in pathogenic fungi, as the ability to scavenge iron from the host environment is essential for proliferation during infection. Fungi have evolved sophisticated strategies to cope with iron-limited conditions encountered during infection, including the uptake of siderophores, which are small molecules that bind extracellular ferric iron with extremely high affinity [32]. *C. albicans* harbors a single *SIT1* gene (ortholog of *S. cerevisiae ARN1*), encoding a transporter that mediates uptake of ferrichrome-type siderophores and contributes to epithelial invasion [57]. Three siderophore-iron transporter genes similar to *SIT1* were identified in *L. parapsilosis*, and two in *Candidozyma auris*, *C. tropicalis*, and *D. catenulata*. Siderophore-iron reductases, which catalyze the reductive release of iron from siderophore complexes prior to transport, are encoded by 12 genes in *C. albicans* and are variably conserved across species: *C. tropicalis* (13 copies), *L. parapsilosis* (8 copies), *C. auris* and *D. catenulata* (6 copies), but only two copies were detected in *D. rugosa* (Supplementary Table 1). The copies detected in *D. rugosa* and *D. catenulata* correspond to *FRE10*, encoding the main ferric-chelate reductase at the cell surface of *C. albicans*. Synteny analysis revealed three tandem copies of *FRE10* with identical gene organization in *D. rugosa*, *D. mesorugosa*, *D. neorugosa*, *D. pseudorugosa*, and *D. catenulata* (Figure 4). In *D. catenulata*, however, a synteny break occurred upstream of the two CDSs encoding hypothetical proteins. In the remaining *Diutina* species, only two *FRE10* genes adjacent to *PWP2* are present.

**Figure 4:**
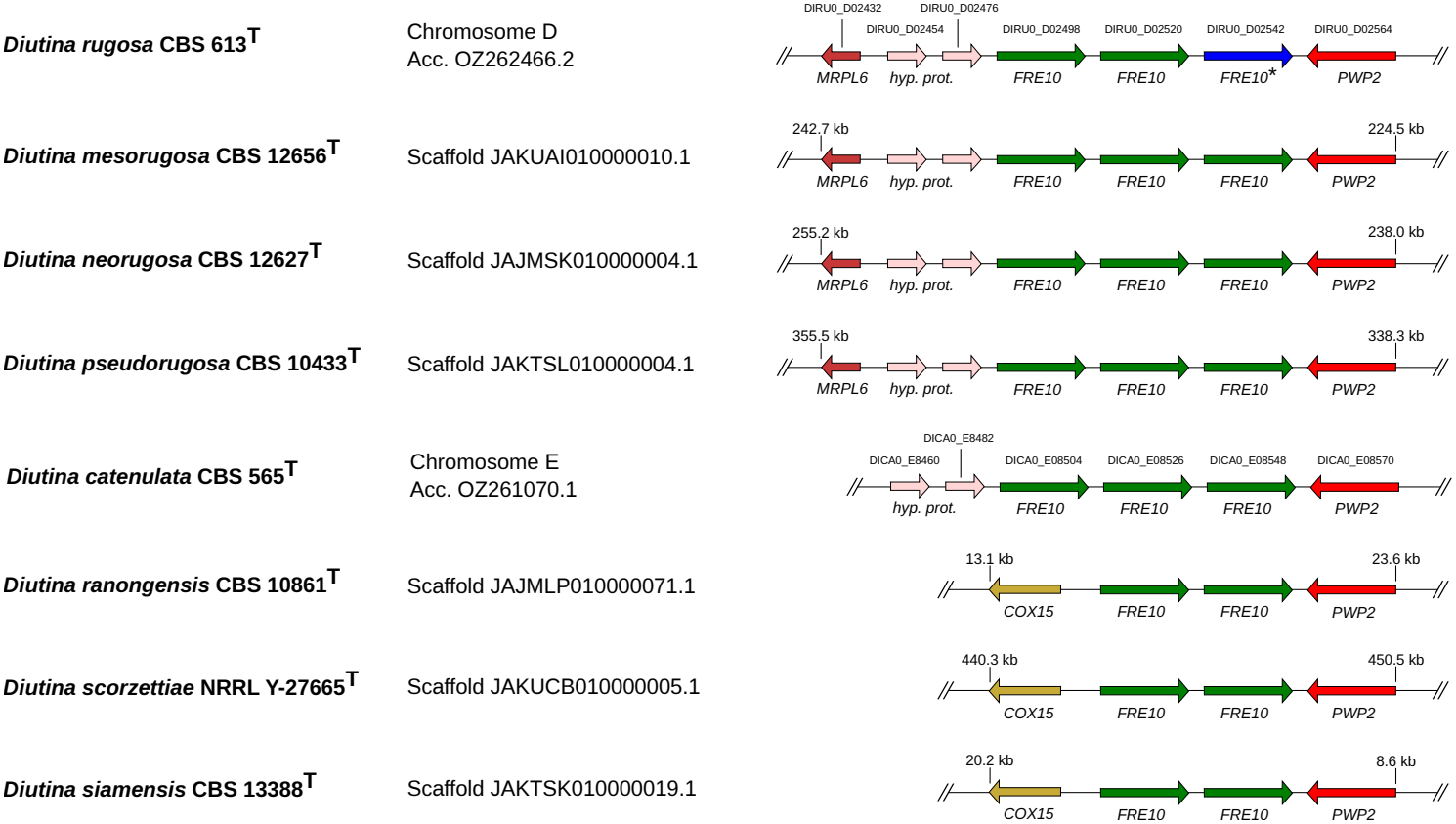
Conserved synteny of the *FRE10* tandem region across *Diutina* species. Species and strain names are indicated on the left, and scaffold or chromosome accession numbers in the middle. For each gene, the locus tag is indicated above (annotated genomes only) and the gene name below. The *FRE10* copy marked with an asterisk in *D. rugosa* was not detected by either orthology or GPI-anchor prediction. *MRPL6* encodes a mitochondrial ribosome component; *COX15* encodes an enzyme involved in heme A biosynthesis; *PWP2* encodes a pre-ribosomal component essential for endonucleolytic cleavage of the 35S rRNA precursor. hyp. prot.: hypothetical/uncharacterized protein.

Altogether, these findings reveal that while the regulatory backbone of antifungal resistance and virulence remains predominantly single-copy and conserved across species, recurrent copy-number amplification of effector genes, particularly multidrug efflux transporters, hydrolytic enzymes, and iron acquisition systems, may underlie the adaptive potential of *D. rugosa* and *D. catenulata* as emerging opportunistic pathogens.

## Discussion

Invasive fungal infections caused by opportunistic yeasts represent a growing public health concern, particularly in immunocompromised patients. The World Health Organization (WHO) has recently recognized the urgency of this threat by publishing a fungal priority pathogens list, which includes several non-*albicans* yeasts such as *C. auris*, *L. parapsilosis*, *C. tropicalis*, *N. glabratus*, and *P. kudriavzevii* [48]. Among emerging species not yet included in this list, *D. rugosa* is increasingly isolated in clinical settings and is recognized as opportunistic pathogens of growing concern [14, 15]. High-quality, thoroughly annotated genome assemblies are therefore essential to support epidemiological surveillance, antifungal resistance studies, and the identification of virulence determinants in this understudied species.

In this context, the chromosome-level genome assembly and thorough annotation of *D. rugosa* CBS 613^T^ presented here, together with the comparative genomic analyses of the *Diutina* genus, provide an improved foundation for future studies on the biology, epidemiology, and pathogenicity of this emerging opportunistic yeast. This assembly represents a substantial improvement over the previously available RefSeq reference [33], raising the proportion of complete single-copy BUSCO genes from 97.1% to 98.9% after thorough manual curation of the annotation.

The phylogenomic analysis based on single-copy genes confirms the monophyly of the *Diutina* genus within the *Debaryomycetaceae*, consistent with the original taxonomic proposal of Khunnamwong et al. [8]. The uncertain boundary between *D. rugosa* and *D. mesorugosa*, highlighted by ANI and *K_r_* values at the edge of species delineation thresholds, warrants further investigation through sequencing of additional strains. The incomplete MTL locus configuration observed in *D. rugosa* CBS 613^T^, and more broadly across the *Diutina* genus, is consistent with impaired sexuality, a conclusion further supported by the clonal population structure previously reported for *D. rugosa* [2, 1].

A large proportion of the secreted proteins of *D. rugosa* (25%) carry a GPI anchor, and 23% of these have a documented role in host-pathogen interaction in *C. albicans*. Furthermore, recurrent copy-number amplification of multidrug efflux transporters and iron acquisition systems was observed in both *D. rugosa* and *D. catenulata*. Whether these CNVs translate into phenotypic differences in drug tolerance or host adaptation remains to be determined experimentally.

In conclusion, this updated genome resource GCA_965362145.2 and the accompanying comparative genomic analyses provide a broader context for interpreting the biology of *D. rugosa* as a medically relevant emerging pathogen.

## Supplementary data

### Supplementary Information

Additional methods and results are available in an accompanying document (PDF).

- **Supplementary Information**

- Supplementary Methods
- Supplementary Results
- Supplementary Figure 1. K-mer abundance in the short-read sequences.
- Supplementary Figure 2. Read mapping depth along the genome assembly.

### Supplementary Table

Additional data are provided in an accompanying spreadsheet document (XLSX).

- **Supplementary Table 1.**

A. *D. rugosa* strain and genome sequencing,
B. assembly and annotation,
C. mapping statistics,
D. transposable elements,
E. genomes used to construct the phylogenomic tree in Figure 2,
F. genome comparison metrics between species of the *Diutina* genus,
G. proteins with predicted GPI-anchor,
H. genes involved in antifungal resistance and virulence in yeast

## Author Contributions

Conceptualization: CN, FB; Data curation: CN, FB; Formal analysis: FB; Funding acquisition: CN; Investigation: CN, FB, AB; Methodology: CC, JMA, MW; Project administration: CN, JMA; Software: FB; Supervision: CN, JMA; Visualization: FB; Writing – original draft: CN, FB; Writing – review & editing: AB, CN, FB.

## Acknowledgements

The authors thank CIRM-Levures (https://cirm-levures.bio-aware.com) for providing the strain. The authors also thank Hugo Devillers (INRAE, Montpellier, France) for bioinformatics assistance.

## Data, script, code, and supplementary information availability

The data generated in this study are provided in the Supplementary Data files and have been deposited in the Zenodo open data repository (https://doi.org/10.5281/zenodo.20117041). Sequencing data and annotated genome were deposited in the European Nucleotide Archive (ENA) at EMBL-EBI under the accession number PRJEB74660 (https://www.ebi.ac.uk/ena/browser/view/PRJEB74660). All accession numbers (Project, BioSample, and Run) are available in the Supplementary Table 1.

## Declaration of generative AI and AI-assisted technologies in the writing process

The authors used Claude (Anthropic, 2026) solely for English language editing, including grammar correction and sentence rephrasing. All scientific content, data, analyzes, and interpretations are the work of the authors, who have carefully reviewed the edited text and assume full responsibility for the final manuscript.

