## Supplementary Information for "New genomic insights into the emerging yeast pathogen *Diutina rugosa*: phylogenomics and antifungal resistance determinants"


Frédéric BIGEY[1], Anita BOISRAME[1,2], Marc WESSNER[3], Corinne CRUAUD[4], Jean-Marc AURY[3], and Cécile NEUVEGLISE[1,*]

[1]SPO, Univ Montpellier, INRAE, Institut Agro, Montpellier, France
[2]AgroParisTech, Université Paris-Saclay, Palaiseau, France
[3]Génomique Métabolique, Genoscope, Institut François Jacob, CEA, CNRS, Univ Evry, Université Paris-Saclay, Evry, France
[4]Genoscope, Institut François Jacob, CEA, Univ Evry, Université Paris-Saclay, Evry, France
[*]correspondence: cecile.neuveglise@inrae.fr


December 14, 2026

#### Contents


**1 Supplementary Methods** **2**

**2 Supplementary Results** **5**

**3 Supplementary Figures** **5**

**4 Supplementary Table** **7**

**References** **8**

### 1 Supplementary Methods

The microbiological techniques, sequencing protocols and genome assembly and annotation procedures used in this study have been described in detail elsewhere [1], and a shortened version is provided below.

#### Yeast culture condition and flow cytometry

Yeast cultures were performed on YPD medium (10 g/L yeast extract, 20 g/L bacto peptone, 20 g/L glucose, 20 g/L agar) at 28 °C with shaking. Yeast cells were prepared for flow cytometry analysis as previously described [2]. DNA labeled with SYTOX R green (Invitrogen) was quantified on a C6 Accuri flow cytometer (Ann Arbor, MI, United States) as previously described [3], with an excitation wavelength of 488 nm and an emission wavelength of 530 nm. Acquisition was performed on 30,000 events observed with gating on forward scatter/side scatter signals.

#### Genomic DNA extraction

To extract yeast DNA (gDNA) used for short-read sequencing, yeast was cultured for at least 36 h. DNA was extracted based on an in-house protocol involving mechanical and chemical lysis, as previously described [2]. To remove small fragments from the gDNA, a purification was performed using AMPure XP beads (Beckman Coulter Genomics, Danvers, MA, USA).

To extract yeast gDNA for long-read sequencing, yeast was cultured overnight. The extraction method was adapted from a protocol developed at Genoscope [4]. Briefly, yeast cells are lysed with zymolyase to generate spheroplasts, which are then chemically lysed in the presence of SDS. The proteins were then removed by precipitation with potassium acetate. Finally, DNA is precipitated with isopropanol, washed with ethanol, and resuspended in TE buffer.

#### RNA extraction

To extract total RNA, yeast was cultured overnight. The TRIzol™ (Life Technologies) method [5] was used to isolate total RNA from $10^9$ yeast cells as previously described [6]. Briefly, cells were quickly washed with cooled (4 °C) nuclease-free water (DEPC-treated), pelleted, frozen in a -80 °C methanol bath, and mechanically lysed by vortexing with glass beads in TRIzol at 4 °C. The liquid phase was collected, and TRIzol was added with chloroform. The mixture was then vortexed, centrifuged, and the supernatant was centrifuged again. RNAs were precipitated with cooled isopropanol and incubated at -20 °C before centrifugation. The resulting pellet was washed twice with ethanol (75%), and dissolved in nuclease-free water. Finally, RNAs were purified using a RNeasy mini kit (Qiagen), and eluted in RNAse-free water.

#### Illumina library preparation and sequencing

The library was prepared with NEBNext DNA Modules Products (New England Biolabs, Ipswich, MA, USA) and an ”on beads” protocol developed by Genoscope. gDNA (250 ng) was used as the starting material. After adapter ligation, the ligated product was amplified by PCR, followed by purification with AMPure XP beads (Beckman). The library was sequenced with an Illumina NovaSeq 6000 instrument (Illumina, San Diego, CA, USA), in paired-end mode, generating 150-base reads.

Following Illumina sequencing, we applied an internal quality control process to the reads that passed the Illumina quality filters. The first step discarded low-quality nucleotides ($Q < 20$) from both ends of the reads. The Illumina sequencing adapter and primer sequences were then removed from the reads and any reads shorter than 30 nucleotides after trimming were discarded. These trimming and removal steps were achieved using in-house software based on the FastX package (https://github.com/institut-de-genomique/fastxtend). In the final step, read pairs corresponding to the phage genome $\phi X$ were discarded using the SOAP aligner [7]. Short Illumina reads were subjected to post-processing to remove low-quality data, as previously described [8, 9]. The Illumina short-read sequencing statistics are reported in the Supplementary Table 1.

#### Illumina RNA-seq library preparation and sequencing

The RNA-seq library was prepared from 100 ng of total RNA using the NEBNext Ultra II Directional RNA Library Prep for Illumina (New England BioLabs) according to the manufacturer's protocol. The libraries were sequenced using an Illumina NovaSeq 6000 instrument (Illumina, San Diego, CA, USA) in paired-end mode, generating 150-bp reads.

#### Long reads library preparation and sequencing

Nine µg gDNA was purified using the Short Read Eliminator XL Kit (Pacific Biosciences, Menlo Park, CA, USA). The library was prepared with 2 µg purified gDNA using the 1D Native barcode genomic DNA (with EXP-NBD104 and SQK-LSK109) provided by Oxford Nanopore Technologies (ONT, Oxford Nanopore Technologies Ltd, Oxford, UK). The sample (pooled with five other barcoded samples) was sequenced using a R9.4.1 MinION flow cell. The reads were basecalled using Guppy version 4.2.5. ONT long-read sequencing statistics are reported in Supplementary Table 1.

#### Long read-based genome assembly

The raw ONT reads were assembled using NECAT with default parameters [10] and a genome size of 20 Mb. The resulting output was polished once with Racon [11] using Nanopore reads, then once with Medaka (model r941_min_high_g360) using Nanopore reads, and twice with Hapo-G 1.3.4 [12] using Illumina short reads.

#### Assembly quality assessment

The KAT software toolkit v2.4.2 was used to control that all read sequences were present in the genome assembly [13]. Validation of the genome structure was performed by mapping the sequencing reads to the assembly using either bwa-mem2 v2.2.1 (short reads, default parameters) [14] or minimap2 v2.30-r1287 (ONT long reads, parameter: -x map-ont) [15].

#### Genome annotation and manual curation

Tandem repeats in genome assemblies were masked using Tandem Repeat Finder [16], while simple repeats and known repeats included in RepBase were masked using RepeatMasker (https://repeatmasker.org) with the parameter `-species Saccharomycetes` [17].

Gene prediction was performed using several proteomes downloaded from NCBI: including *Dujonia railenensis* (formerly *Candida railenensis*), *Debaryomyces hansenii*, *D. rugosa*, *Huiozyma naganishii* (formerly *Kazachtania naganishii*) and *K. africana*, which were aligned against the genome in a two-step strategy. To rapidly locate the regions of the genome that correspond to these proteins, we used BLAT version 36 with default parameters [18]. We retained the best match and matches with a score

$\geq 90\%$ of the best match score. The alignments were then refined using Genewise version 2.2.0 with default parameters [19], as this approach is more accurate to detect intron/exon boundaries. We retained alignments if $> 75\%$ of the protein length could be aligned with the genome.

RNA-seq reads were used to detect expressed and/or specific genes. The reads were mapped to the genome assembly using HISAT2 version 2.2.1 with default parameters [20]. The assembled transcripts were obtained using Stringtie version 2.2.1 [21] with the following parameters: `-p 16 -v -m 150`. Only the most highly expressed transcript was retained at each genomic locus.

Proteins and transcripts were combined using Gmove, an easy-to-use predictor that does not require precalibration [22] and is available on GitHub (https://github.com/institut-de-genomique/Gmove). Genes with $> 50\%$ untranslated regions and a coding sequence (CDS) length of less than 300 bp were excluded.

RNA-seq data were used for the manual expert curation of gene models to identify missing genes and correct intron splice sites. To this end, RNA-seq reads were mapped against genome assembly using HISAT2 with the following parameters: `--rna-strandness FR --max-intronlen 3000`. The results of RNA-seq mapping (BAM files) were displayed using the Artemis genome browser v18.2.0 [23]. Manual changes were made to the structural annotations within the browser to correct intron splice sites.

The completeness of the annotation was assessed using BUSCO v6.0.0 [24], with the following parameters: `-m protein -l saccharomycetes`. The latest available lineage (saccharomycetes_odb12) contained 2319 proteins [25]. Functional annotation was performed using go-FAnnoT software (https://github.com/hdevillers/go-fannot), which assigns annotations based on homologies found in the curated UniProt database (release 2025_01).

In addition to predicting protein-coding genes, tRNA genes were identified using tRNAscan-SE v2.0.5 [26]. A BLASTN search was also conducted to detect the presence of a complete rDNA unit, including 18S, 5.8S, 26S and 5S rRNA genes. The reference sequences of *Candida anglica* [3] were used for this analysis.

### 2 Supplementary Results

#### Assembly quality assessment

First, an analysis of the k-mer spectra was performed on the short Illumina sequencing reads and compared to that from the assembled genome. This can help identify assembly artifacts such as collapsing or expanding events, or detect repeat regions. This analysis did not revealed any artifact duplications or missing k-mer in the assembly (Supplementary Figure 1). The k-mer spectra clearly shows a distributions typically observed for haploid genome.

Second, structural assembly validation was performed by mapping the sequencing reads to the genome. Reads mapped evenly along the genome, suggesting that no evidence of misassembly was detected (Supplementary Figure 2).

### 3 Supplementary Figures

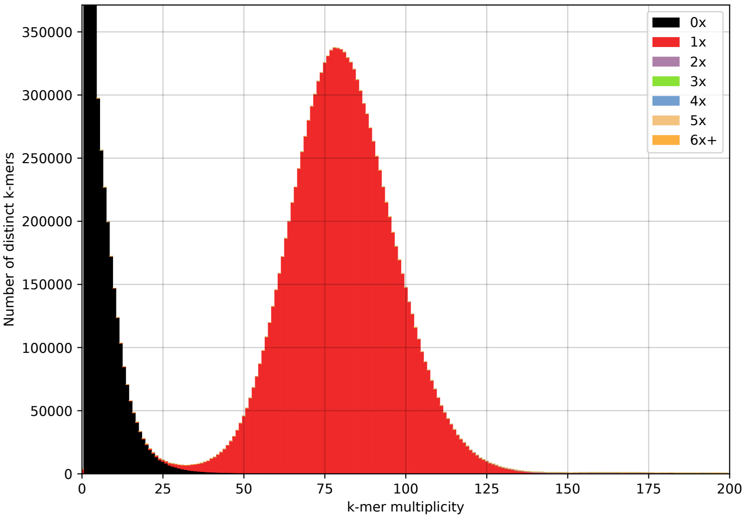


**Supplementary Figure 1. K-mer abundance in the short-read sequences**. The x-axis shows the k-mer multiplicity, i.e. the number of times a given k-mer is found in the reads, and the y-axis shows the number of distinct k-mers observed at each multiplicity. Colors indicate how many times each k-mer is present in the assembly: absent ($0\times$, black), once ($1\times$, red), twice ($2\times$, purple), and so on. The peak of absent k-mers ($0\times$, black) at multiplicities below 25 corresponds to k-mers spanning sequencing errors, which are not found in the assembly because such errors are corrected during assembly.

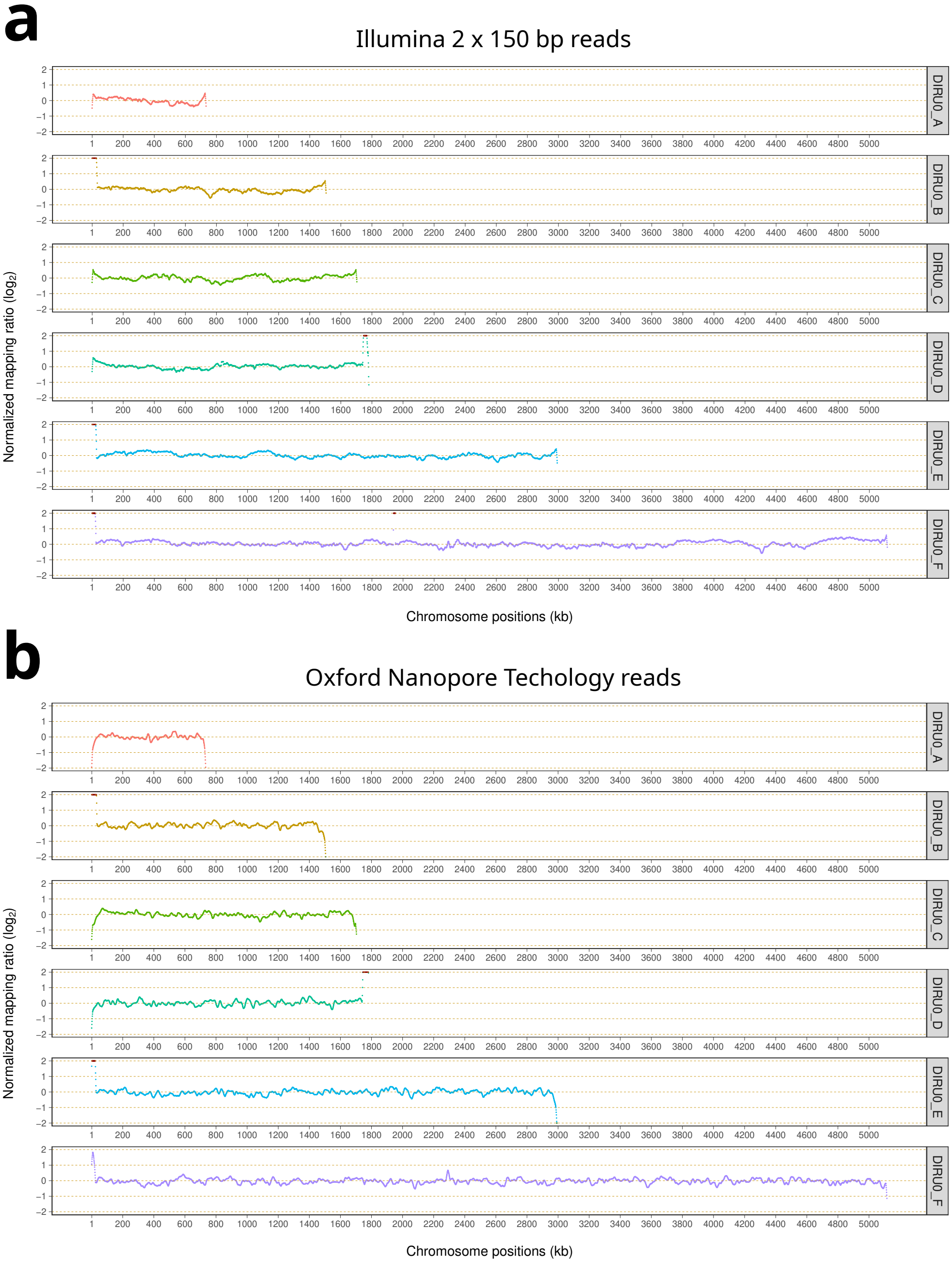


**Supplementary Figure 2. Mapping depth along the genome assembly**. No notable variation is observed, except at the telomeric repeats. **a** Illumina short reads. **b** Oxford Nanopore Technologies (ONT) long reads.

### 4 Supplementary Table

Additional spreadsheet document (XLSX)

- **Supplementary Table 1.**

  A. *D. rugosa* strain and genome sequencing,

  B. assembly and annotation,

  C. mapping statistics,

  D. transposable elements,

  E. genomes used to construct the phylogenomic tree in Figure 2,

  F. genome comparison metrics between species of the *Diutina* genus,

  G. proteins with predicted GPI-anchor,

  H. genes involved in antifungal resistance and virulence in yeast
